# Disentangling Information Sharing in Multiple-Output Systems with a Common Input: A Backward Partial Information Decomposition Approach to Cardiovascular and Cerebrovascular Variability

**DOI:** 10.64898/2026.12.23.776045

**Authors:** Roberta Saputo, Vlasta Bari, Riccardo Pernice, Alberto Porta, Luca Faes

## Abstract

**Objective:** Multivariate physiological interactions are typically investigated by assessing how multiple input signals contribute to a common output. We develop a backward partial information decomposition (PID) framework to address the complementary problem of characterizing how information from a common input is represented across multiple outputs.

**Methods:** The framework quantifies conditional mutual information (cMI) between the past of a common input and the present states of multiple outputs, conditioned on the past of a confounding process. We use backward PID to decompose this cMI into unique, redundant, and synergistic components, which are estimated using linear parametric models and reduced-submodel identification.

**Results:** We analyzed cardiovascular and cerebrovascular variability in patients with recurrent syncope and healthy controls during supine rest, early head-up tilt, and late tilt, considering mean arterial pressure (MAP) as the input, heart period (HP) and mean cerebral blood velocity (MCBv) as outputs, and respiration (RESP) as the confounder. In controls, early tilt increased joint and individual cMI, redundancy, and synergy, while unique contributions remained unchanged. In patients, cMI and PID measures were generally higher during late tilt than at rest. Notably, unique MAP-related information represented in MCBv increased significantly from rest to late tilt.

**Conclusion:** The results revealed information-sharing patterns consistent with coordinated baroreflex and cerebral pressure-to-flow regulation. Increased unique MAP-related information in MCBv during late tilt suggested an altered cerebrovascular response associated with presyncope.

**Significance:** This framework provides a novel approach to disentangling multivariate dynamic interactions and characterizing information sharing in complex physiological systems with potential confounders.

## I. Introduction

Many real-world systems, including ecosystems, stock markets, the global climate, the brain, and physiological systems, can be viewed as complex systems represented by networks of interacting components that dynamically evolve over time [1]. Their interactions can be described by mathematical relationships among internal and external signals, which convey information about the system’s state and dynamics [2]. Depending on their role, these signals can be broadly categorized as *input signals*, representing driving factors of system evolution; *output signals*, describing the system response to changes in the inputs; and *confounding signals*, which affect both input and output and may obscure their underlying relationship [1], [3]. This framework is particularly relevant to physiological systems, where intertwined regulatory mechanisms can cause a common input to simultaneously influence multiple outputs [4]. For example, changes in mean arterial pressure (MAP) affect heart period (HP) variability through the baroreflex [5] and mean cerebral blood velocity (MCBv) through cerebrovascular regulation [6]. In this setting, respiration (RESP) acts often as a confounding process as it affects HP through respiratory sinus arrhythmia [7] and MAP through changes in intrathoracic pressure, thereby also influencing MCBv [3], [8].

Developing models that capture multivariate dynamic interactions remains challenging when multiple processes and confounding factors are involved. Classical system-theoretic approaches describe input-output relationships through single-input single-output (SISO), multiple-input single-output (MISO), single-input multiple-output (SIMO), and multiple-input multiple-output (MIMO) configurations [9], [10]. A classical representation of a multivariate dynamical system is provided by the vector autoregressive (VAR) model [11], which describes the joint dynamics of a MIMO system and characterizes its input-output relationships through model coefficients or transfer functions. The VAR representation also allows the analysis of selected SISO, MISO, and SIMO subsystems through the corresponding scalar or vector transfer functions. Notably, MISO and SIMO offer complementary perspectives focusing on how multiple inputs relate to a common output and how a common input relates to multiple outputs, respectively.

Transfer-function approaches characterize input-output relationships in terms of dynamical transformations, quantifying how input dynamics are transmitted to outputs [10]. However, although these representations characterize the dynamical coupling between processes, they do not directly quantify how information is distributed or shared across multiple inputs or outputs. This motivates a complementary perspective based on information dynamics, which extends information-theoretic concepts to coupled dynamical processes [12], [13]. In this context, predictive information quantifies the mutual information between the present state of an output process and the past of one or more input processes [14], while transfer entropy quantifies the additional information provided by the past inputs about the present output, conditional on its own past [15]; both measures have been widely used to characterize directed dynamical dependencies in physiological systems, also in the presence of confounding processes [3], [16], [17], [18]. Furthermore, the Partial Information Decomposition (PID) framework [19], which provides a principled way to decompose the information that multiple sources provide about a target variable, has recently been combined with multivariate predictive information and transfer entropy measures to quantify the unique, redundant, and synergistic information shared in physiological networks between several inputs and a target process [20], [21], [22].

Remarkably, existing applications of information dynamics to physiological processes have predominantly considered MISO settings. In particular, PID applications have followed the conventional *forward* formulation, in which the past states of multiple inputs provide information about the present state of a common output. By contrast, the complementary SIMO problem—how information from a common input is represented across multiple outputs—has received much less attention. To address this gap, the present work introduces a *backward* PID approach [23], in which the present states of multiple output processes are treated as sources and the past state of their common input as the target. This reverse source-target organization enables input-related information to be decomposed into unique, redundant, and synergistic contributions, offering a largely unexplored perspective on multivariate physiological interactions. We develop a framework for characterizing dynamical systems in which a common input drives multiple outputs in the presence of a potential confounding process. Conditional mutual information (cMI) quantifies the information shared between the past input and the present outputs, conditioned on the past confounder, and PID further decomposes this information into components uniquely represented in individual outputs, redundantly shared across outputs, or available only from their joint consideration. We apply the framework to cardiovascular (CV) and cerebrovascular (CB) regulation, considering MAP as the common input, HP and MCBv as the outputs, and RESP as a potential confounder affecting these processes and their interactions. This approach allows us to investigate the individual contributions of arterial baroreflex and pressure-to-flow regulation, as well as their information overlap and synergy, in patients with syncope and healthy controls undergoing postural stress. Understanding these interactions is essential to elucidating how cardiovascular stability and cerebral perfusion are maintained during postural stress and how their impairment may contribute to syncope. We hypothesize that postural stress alters not only the individual contributions but also their redundancy and synergy, with potentially different patterns in patients and controls.

## II. Methods

### A. Predictive Information in SIMO systems

Let **S** = {**S**_*n*_}_*n*∈ℤ_ be a discrete-time, real-valued *M*-dimensional random process, which without loss of generality is supposed to have zero mean. The process is considered as descriptive of a SIMO system affected by a confounding input by partitioning it as **S** = {*X*, **Y**, *Z*}, where *X* is the scalar input process, **Y** = {*Y*_1_, …, *Y*_*N*_ } is the *N*-dimensional output process, and *Z* the scalar confounding process (*N* = *M* − 2, Fig. 1a). Let us further denote by *X*_*n*_, **Y**_*n*_, *Z*_*n*_ the variables sampling the processes at the present time *n*, and by *X*_*<n*_, **Y**_*<n*_, *Z*_*<n*_ the variables sampling their past states. Then, the predictive information provided by the input process to the outputs accounting for the effect of the confounding input is quantified as:

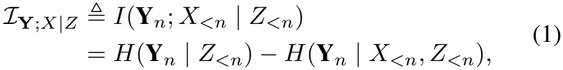

where *I*(·; ·|·) denotes conditional mutual information (cMI) and *H*(·|·) denotes conditional entropy (CE) [24]. The cMI (1) measures the information shared between *X*_*<n*_ and **Y**_*n*_, when *Z*_*<n*_ is known (see Fig. 1b for a depiction of the involved variables). As such, it is taken as the overall predictive information about the outputs that is decomposed through the approach illustrated in the next section.

**Fig. 1.**
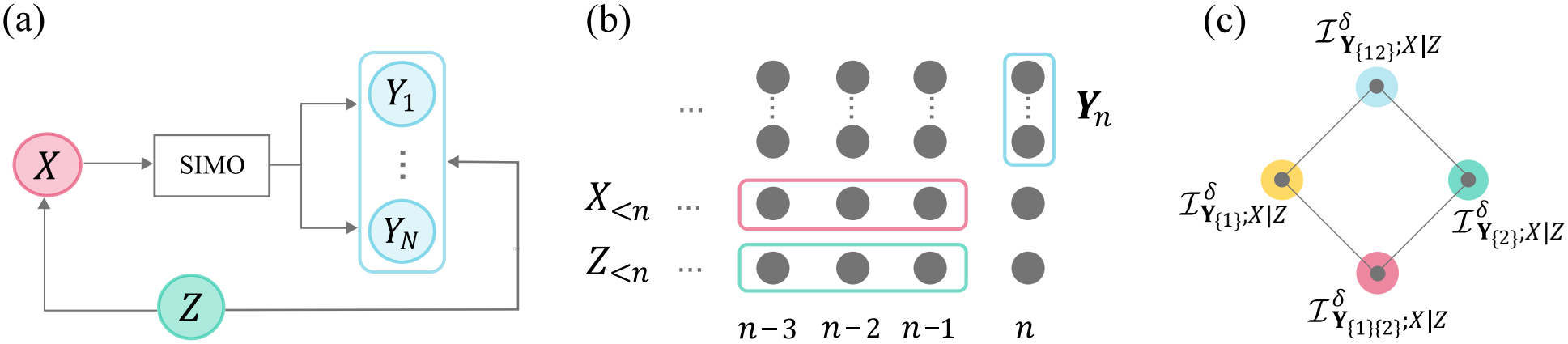
Graphical representation of (a) SIMO process, with *X* denoting the input, *{Y*_1_, …, *Y*_*N*_ *}* the multiple outputs, and *Z* the confounding process; (b) variables used for the computation of cMI, where **Y**_*n*_ denotes the present state of the vector output process, whose components are taken as sources for the backward PID, *X*_*<n*_ denotes the past state of the input process, which is taken as target of the backward PID, and *Z*_*<n*_ denotes the past states of the confounding process, which is taken as conditioning variable in the cMI; (c) cMI redundancy lattice for *N* = 2 sources, where the four atoms identify the contributions to the total cMI *ℐ*_Y;*X*|*Z*_.

### B. Backward Partial Information Decomposition

The framework of Partial Information Decomposition (PID) was introduced by Williams and Beer [19] to dissect the multivariate mutual information between multiple *source* variables and a *target* variable into contributions reflecting unique, redundant and synergistic contributions of the sources to the target. Here we exploit the application of PID to dynamic systems known as backward PID [23] to dissect the predictive information of SIMO processes with confounding inputs. Specifically, we consider the past of the input process, *X*_*<n*_, as the PID target variable, and the present of the output processes, *Y*_*i,n*_, *i* = 1… ., *N*, as the sources. Moreover, we take the cMI defined in (1) as the multivariate information to be decomposed. According to PID, this quantity is expanded as the sum of *partial information* atoms quantifying the information provided about the target by specific collections of sources grouped within a mathematical lattice structure A:

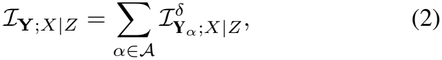

where *A* collects all subsets of sources such that no subset is a superset of any other (e.g., A = {{1}{2}, {1}, {2}, {12}} for *N* = 2 sources, see Fig. 1c), and the patial information 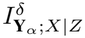 is the part of the cMI associated to the atom *α* = {*α*_1_, …, *α*_*J*_ } ∈ A; **Y**_*α*_ denotes the set of subsets of PID sources indexed by the *α*^th^ atom, with *α*_*j*_ ⊆ {1 · · · *N* }, 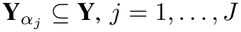.

The PID is operationalized by introducing a so-called *redundancy function* ℐ^∩^, which is computed for any given atom in a way such that it aggregates the partial information ℐ^*δ*^ of all the atoms positioned at the same level or below in the lattice. In our context, this corresponds to require that the redundant cMI of the atom *α* satisfies the relation:

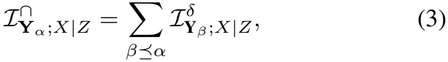

where ⪯ identifies precedence based on the partial ordering imposed by the lattice structure. Given (3), if the redundant cMI is known the cMI amounts associated to all atoms can be retrieved iteratively starting from the bottom of the lattice or compactly via Moebius inversion [25]. Therefore, solving the PID amounts to define the redundant cMI 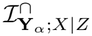 for each atom *α* ∈ *A*. For the atoms formed by a single subset of sources, the redundant cMI is defined satisfying the self-redundancy property, i.e. 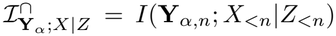 if |*α*| = *J* = 1. For the atoms with larger cardinality, the redundancy function needs to be defined according to one of the many available definitions [26]; here we make use of the minimum MI definition [27], whereby the redundant cMI is defined, for the atom *α* = {*α*_1_, …, *α*_*J*_ } with *J >* 1, as the minimum of the cMI between the target variable and each subset of sources as:

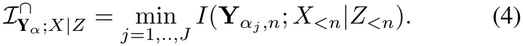

Despite its tendency to overestimate redundancy, the minimum MI PID is extensively used because of its simplicity and versatility, and is commonly employed for Gaussian data where it encompasses several previously proposed PID formulations [27].

For the case of *N* = 2 PID sources where the lattice has |A| = 4 atoms (Fig. 1c), the above treatment results in a straightforward decomposition where each partial information atom has a clear meaning. Specifically, (4) becomes the minimum between the cMIs associated with each output process, quantifying the overlapping information provided by the past of the input process to the present of both the output processes and denoted as redundant cMI:

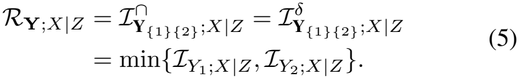

Then, the application of (3) leads to quantify the unique information provided by the past of the input exclusively to the present of one of the two outputs with the unique cMI:

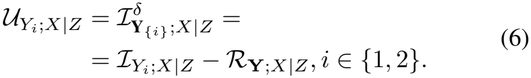

Finally, the partial information of the upper atom quantifies the emergent information provided by the past of the input to the present of the two outputs appearing only when the outputs are considered jointly, denoted as synergistic cMI:

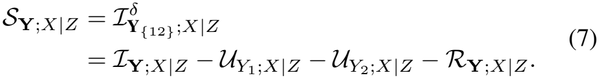

### C. Computation for Linear Systems

The cMI terms needed to implement the measures defined in the previous section can be efficiently computed, exploiting the tight connection between information measures and linear regression that holds for multivariate jointly Gaussian variables [28], in the frame of VAR modeling. The first step is to represent the whole analyzed process **S** through the VAR model [11]:

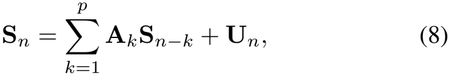

where *p* is the model order, **A**_*k*_ are *M* × *M* coefficient matrices, and *U*_*n*_ is a white noise innovation process with positive-definite covariance matrix 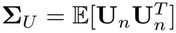.

Starting from the model (8), it is possible to define *submodels* which describe the interaction between the present and past states of subset of processes [29]. The submodels which are relevant to our analysis are those describing the regression of the present state of any subset of the vector output process **Y**_*α*_ ⊆ **Y**, on the past states of the confounding process *Z*_*<n*_, either taken alone or in combination with the past of the input process *X*_*<n*_. Aggregating the input and confounder processes in the vector **W** = {*X, Z*} and considering the case of *N* = 2 outputs, these submodels are formulated as:

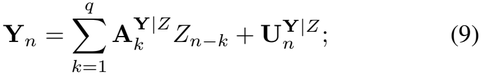

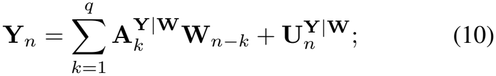

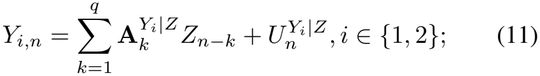

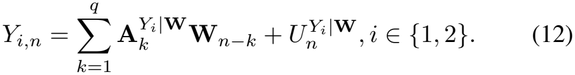

The submodels describe the regression of the two outputs on the confounder (Eq. 9) and on both input and confounder (Eq. 10), and the regression of one single output on the confounder (Eq. 11) and on both input and confounder (Eq. 12).

Crucially, under the assumption of joint Gaussianity, each of the submodels (9-12) allows to compute the CE of the predicted variable given the predictors through a logarithmic transformation of the generalized variance of the innovations; for the model predicting the present of **Y**_*α*_ from the past of a generic regressor process **V**, the CE becomes 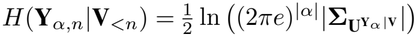 . This computation, together with the fact that any cMI is obtained as the difference between two CE terms (see, e.g., Eq. 1), leads to calculate the predictive information (1) as:

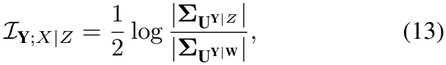

and the cMI associated to each output process as:

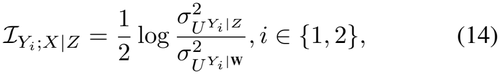

where |**Σ**| and *σ*^2^ denote respectively generalized variance and variance. Then, the redundant and unique cMI are calculated using (14) in (5) and (6), and the synergistic cMI is calculated using (13) and (14) in (7), completing the computation.

### D. Practical Estimation

In practical analysis, the VAR model (8) is identified from a multivariate time series by means of the ordinary least square (OLS) approach [11], after selecting the order *p* according to information criteria like the Akaike Information Criterion (AIC) or the Bayesian Information Criterion (BIC) [30]. The full model parameters **A**_*k*_ and **Σ**_**U**_ can be used to derive the parameters of all submodels (i.e., 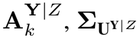 in (9), 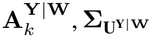 in (10), 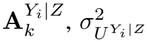 in (11), and 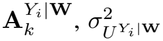 in (12) through a two-step procedure that involves (i) deriving the time-lagged covariance structure of the overall process **S**, and (ii) rearranging the such structure to extract the elements related to the auto- and cross-covariances of the regressors and predicted variables for the investigated submodel. The first step is performed by solving the Yule-Walker equations associated to the full model, while the second step leads to determine the innovation variances to be used to assess CE and cMI under the Gaussian assumption. Details on this procedure are reported in [16] and [29].

The approach summarized above is fundamental to allow precise estimation of all the partial variances derived from the submodels directly from the parameters of the full VAR model, without the need to re-identify the submodels from subsets of data. It is worth noting that the order *q* of the submodels theoretically tends to infinity because a sub-process of a VAR process generally has a moving average component [29]. In practical analysis, this order is typically set to moderately high values to capture the decay of the correlations at increasing lags [31].

## III. application to Physiological Time Series

This section describes the application of the methodology described above to the joint assessment of the CV and CB interactions starting from the variability of MAP taken as common input and the variability of HP and MCBv as output processes, in the presence of RESP acting as a potential confounder of the interactions.

### A. Subjects and experimental protocol

The study involved thirteen subjects prone to syncope (SYNC, age: 28 ± 9 yrs; 5 males) and thirteen age and gender-matched control individuals (nonSYNC, age: 27 ± 8 years; 5 males) enrolled at the Neurology Division of Sacro Cuore Hospital, Negrar, Italy. The study adhered to the principles of the Declaration of Helsinki for medical research involving humans and was approved by the local Ethical Committee [32]. Written informed consent was obtained from all subjects prior to enrollment. The SYNC group had a history of syncope with more than three unexplained events per year in the previous two years. Their propensity to faint was assessed in the laboratory via prolonged head-up tilt protocol. The status of nonSYNC individuals was verified via similar clinical procedures and the prolonged head-up tilt test certified their resistance to syncope. Before starting the protocol, subjects avoided drinking caffeine and alcoholic beverages for 24h, and no individuals of both groups were taking medications affecting CV and/or CB control.

Participants were evaluated at rest the in supine position (10 min) and during head-up tilt test with table inclination of 60° (up to 40 min). Prolonged tilt induced signs of vasovagal presyncope (i.e., progressive hypotension and reflex bradycardia leading to partial loss of consciousness) in all SYNC subjects, with different timings. When these signs were reported, the subjects were returned to the resting position and a spontaneous recovery occurred. No presyncope signs were observed in any of the nonSYNC subjects. Acquisitions were carried out in the morning in a temperature-controlled environment, with subjects lying on a tilt table supported by two belts at the thigh and waist levels, and the feet in contact with the footrest of the table. Further details on the experimental protocol can be found in [33], [32].

### B. Signal acquisition and time series extraction

Lead-II electrocardiogram (ECG), derived by surface electrodes, continuous photoplethysmographic arterial blood pressure (ABP) signal from the middle finger of the right hand via a volume-clamp device (Finapres Ohmeda, Medical Systems, Enschede, The Netherlands), cerebral blood velocity (CBv) signal from the middle cerebral artery through a transcranial Doppler ultrasound device, (Multi-Dop T, DWL, 2 MHz, Compumedics, San Juan Capistrano, CA, USA) and respiratory activity signal through a piezoelectric thoracic belt were synchronously recorded at a sampling rate of 1 kHz. CBv was acquired on both right and left middle cerebral arteries, but only one signal was then used for obtaining the corresponding time series, on the basis of its quality and signal-to-noise ratio. CBv and respiratory signals were pre-processed as described in [8], [32].

Starting from the acquired signals, beat-to-beat variability series were extracted for each subject over the entire recording. Then, three windows of *N* = 250 points were chosen, as shown in Fig. 2: (i) supine rest (SR) in the resting phase suitably far from transient between REST and HUT, (ii) early tilt (ET), starting after the onset of the tilt phase, excluding the transient trend of physiological variables due to change in position, and (iii) late tilt (LT), starting at least 5 min after the ET window for nonSYNC subjects, or selected as the last stationary window ending just before the progressive hypotension and reflex bradycardia that mark the beginning of presyncope (16 ± 8 min after head-up tilt) for SYNC patients. The HP time series was computed as the sequence of the temporal distances between two consecutive *R*-wave peaks from the ECG, detected by using parabolic interpolation and minimum jitters. MAP and MCBv time series were obtained respectively by integrating the waveform of the ABP and CBv signals within each detected diastolic pulse interval (i.e., the time interval between two consecutive minimum of AP and CBv values within each HP, respectively), divided by the duration of the interval itself [8]. The RESP time series was obtained by sampling the respiratory signal at the onset of each detected *R*-peak. The effect of ectopic beats or isolated arrhythmic events were mitigated via linear interpolation between the closest unaffected values; corrections did not exceed 5% of the total sequence length.

**Fig. 2.**
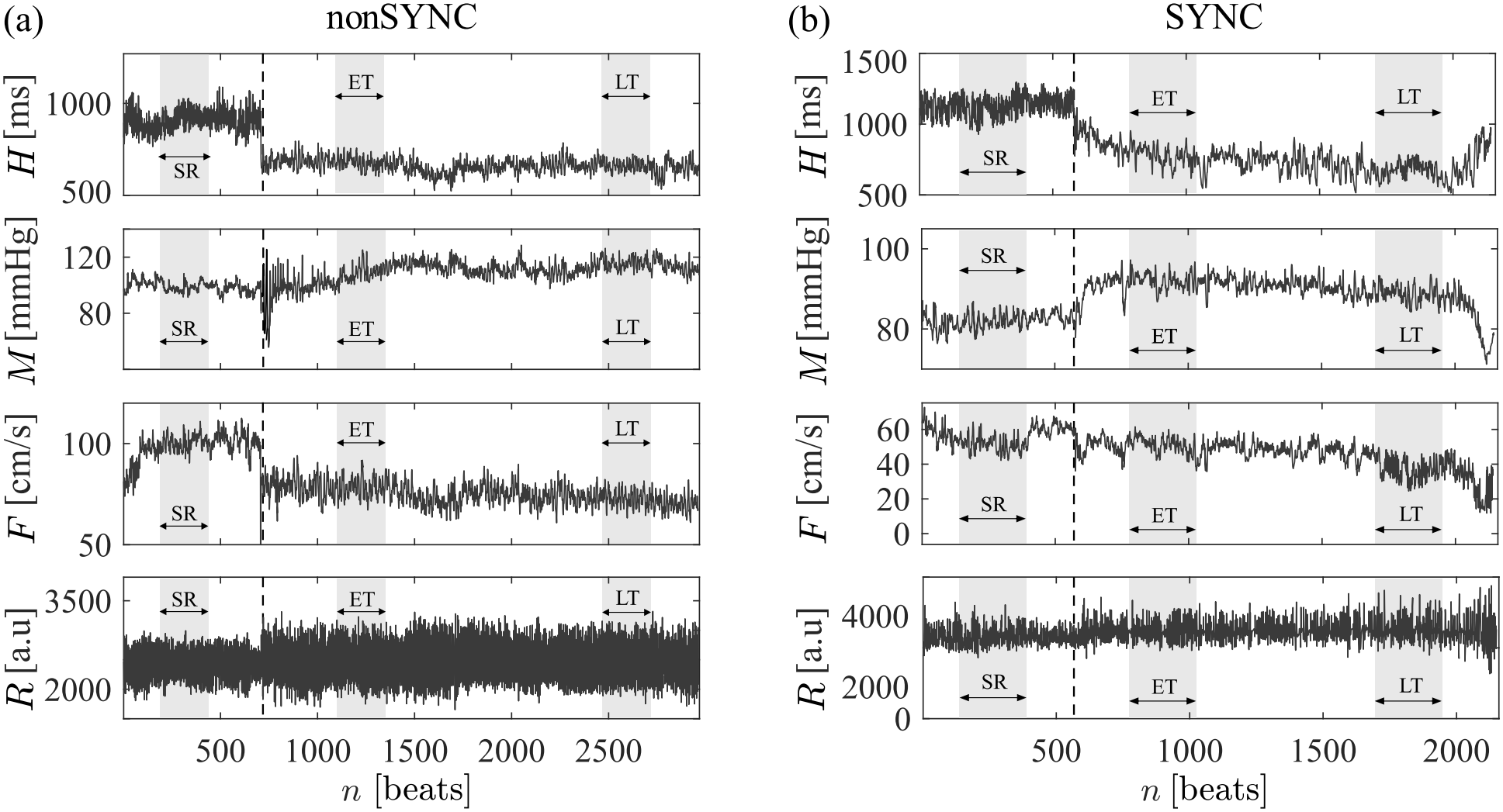
Representative example of the variability series of HP (series *H*), MAP (series *M*), MCBv (series *F*) and RESP (series *R*) acquired during the whole experimental protocol for a nonSYNC subject (a) and a SYNC patient (b). The three 250-point windows selected for the analysis (SR: supine rest, ET: early tilt, LT: late tilt) are indicated for each time series. The dotted lines mark the beginning of head-up tilt. The effect of syncope is noticeable in (b) after LT, with a simultaneous decrease of *M* and *F*, and an increase of *H*, not observed in (a).

### C. Data analysis

For the analysis, beat-to-beat variability time series of HP, MAP, MCBv, and RESP were considered as realizations of the random processes labelled as *H, M, F* and *R*. First, standard time-domain statistical parameters such as the mean (*µ*) and variance (*σ*^2^) were computed on the four series measured across participants and experimental conditions. Then, the series were de-trended using a zero-phase high-pass filter with cut-off frequency of 0.0156 cycles/beat, normalized to zero mean and tested for stationarity using the Augmented Dickey-Fuller test [34].

The joint analysis of CV and CB dynamics was performed by modeling the four time series as a SIMO process with confounding input, where *M* = *X* is taken as the input, *H* = *Y*_1_ and *F* = *Y*_2_ are taken as the outputs, and *R* = *Z* is taken as the confounder. First, a VAR model in the form of (8) was fit on the four time series via OLS identification, setting the order with the AIC criterion with maximum scanned order equal to 14 [18]. Then, six reduced models in the form of (9-12) were identified for the computation of the cMI quantities needed to perform PID; the variables selected for each reduced model are depicted in Fig. 3. Identification of these models led to compute the partial covariances related to the CEs terms forming the cMIs ℐ_*H,F* ;*M*|*R*_ (Fig. 3a), ℐ_*H*;*M*|*R*_ (Fig. 3b), and ℐ_*F* ;*M*|*R*_ (Fig. 3c). The order *q* of the reduced models was set to 20, in line with previous studies [21]. Then, the backward PID of the joint cMI for *N* = 2 source variables was performed, yielding unique, redundant and synergistic contributions, respectively labelled as *U*_*H*;*M*|*R*_, *U*_*F* ;*M*|*R*_, *ℛ*_*H,F* ;*M*|*R*_ and *S*_*H,F* ;*M*|*R*_. Moreover, the redundancy-synergy balance and the unique balance indices were computed, respectively as Δ_*ℛ*−*S*_ = *ℛ*_*H,F* ;*M* |*R*_ − *S*_*H,F* ;*M* |*R*_ and 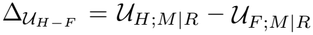.

**Fig. 3.**
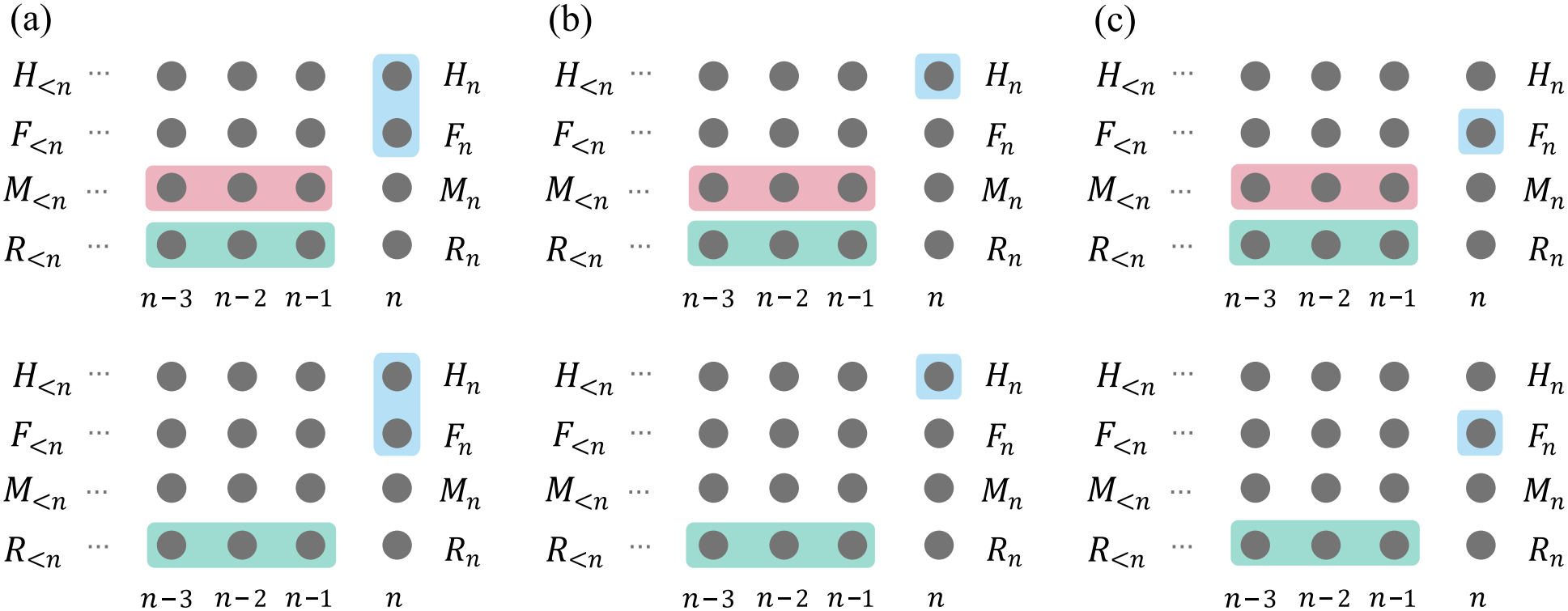
Graphical representation of the reduced models used for the computation of the cMIs *I*_*H,F* ;*M*|*R*_ (a), *I*_*H*;*M*|*R*_ (b), and *I*_*F* ;*M*|*R*_ (c). In each panel, the red, blue and green color shades encompass the variables taken included in the models from the input process *M* (series MAP), the output processes *H* (series HP) and/or *F* (series MCBv), and the confounding process *R* (series RESP).

Statistical analysis was performed first individually for each participant and condition, and then at the group level. Single-subject analysis was aimed at testing the statistical significance of each index, and was performed by generating surrogate time series by randomly shuffling the order of the target samples (i.e., samples of *H* and *F*) taken separately [35]. This procedure destroys temporal correlations between the past and present values of the processes, fulfilling the null hypothesis of uncorrelated time series with preserved marginal probability distributions [36]. The cMI and PID measures were computed on 100 realizations of the surrogate series, and for each measure the original value was deemed as statistically significant if it exceeded the 95^*th*^ of its distribution over the surrogates. Only the measures of information balance, which can take both positive and negative values, were deemed as statistically significant if their value was respectively above the 97.5^*th*^ or below the 2.5^*th*^ percentile of the surrogate distribution. At the group level, given the limited sample size, the non-parametric Friedman test was used to assess the statistical significance differences of each index across conditions (i.e., SR, ET, LT), followed by the non-parametric Wilcoxon signed-rank test for paired data with Bonferroni correction for multiple comparisons to test pairwise differences between distributions (i.e., ET vs. SR, LT vs. SR, LT vs. ET). Finally, paired Wilcoxon signed-rank test was also used to assess statistical differences between unique terms, and between redundancy and synergy within each phase and group (5% significance level). Data analysis was performed using MATLAB R2021b (The Mathworks, Inc.).

### D. Results

Table 1 reports the mean and variability of the time domain parameters computed on the *H, M* and *F* time series during SR, ET and LT conditions for both the nonSYNC and SYNC groups. A statistically significant decrease in *µ*_*H*_ (ET vs. SR, LT vs. SR) and *µ*_*F*_ (ET vs. SR) was observed in nonSYNC subjects. Conversely, in the SYNC patients, *µ*_*H*_, *µ*_*F*_ (ET vs. SR, LT vs. SR, LT vs. ET), and 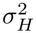 (ET vs. SR) decreased significantly, whereas *µ*_*M*_ (ET vs. SR) increased significantly.

**TABLE I.** Time-domain parameters.

|  | **nonSYNC** |  |  | **SYNC** |  |  |
|  | SR | ET | LT | SR | ET | LT |
|---|---|---|---|---|---|---|
| *μ<sub>H</sub>* (ms) | 804.23 ± 124.20 | 674.01 ± 107.32* | 672.98 ± 133.12* | 912.29 ± 146.39 | 749.30 ± 107.96* | 649.23 ± 124.07*# |
| *σ*<sup>2</sup><sub>*H*</sub> [ms<sup>2</sup>] | 2069.90 ± 2111.94 | 1790.07 ± 1127.09 | 1189.10 ± 603.84 | 4360.19 ± 4477.02 | 2551.80 ± 2212.29* | 1816.77 ± 2079.36 |
| *μ<sub>M</sub>* [mmHg] | 99.15 ± 17.03 | 95.30 ± 12.43 | 92.92 ± 11.67 | 84.33 ± 13.98 | 96.83 ± 17.36* | 92.97 ± 15.14 |
| *σ*<sup>2</sup><sub>*M*</sub> [mmHg<sup>2</sup>] | 21.81 ± 22.20 | 22.30 ± 13.78 | 18.77 ± 13.81 | 12.28 ± 9.09 | 17.17 ± 9.03 | 21.36 ± 11.51 |
| *μ<sub>F</sub>* [cm s<sup>−1</sup>] | 71.18 ± 24.64 | 61.19 ± 19.56* | 61.17 ± 15.67 | 64.44 ± 17.26 | 58.17 ± 16.62* | 50.66 ± 17.36*# |
| *σ*<sup>2</sup><sub>*F*</sub> [cm<sup>2</sup> s<sup>−2</sup>] | 20.94 ± 16.54 | 34.50 ± 26.36 | 18.50 ± 13.87 | 57.89 ± 108.82 | 60.90 ± 127.62 | 46.30 ± 68.04 |

*Abbreviations:* *H*, heart period; *M*, mean arterial pressure; *F*, mean cerebral blood velocity; nonSYNC, subjects without a history of recurrent postural syncope; SYNC, subjects with a history of recurrent postural syncope; SR, supine rest; ET, early tilt; LT, late tilt. Values are reported as mean ± standard deviation (SD). Wilcoxon signed-rank test for paired data with Bonferroni correction for multiple comparisons (N=3). \*: (p<0.0167) for ET vs. SR and LT vs. SR; #: (p<0.0167) for LT vs. ET.

The results of the analysis of cMI and PID performed on the nonSYNC subjects are shown in Fig. 4, reporting the distributions across participants of the measures computed in the three experimental conditions. Considering the cMI measures (Fig. 4a,b), a statistically significant increase of ℐ_*H,F* ;*M*|*R*_, ℐ_*H*;*M*|*R*_, ℐ_*F* ;*M*|*R*_ was observed moving from SR to ET, documenting an activation of both CV and CB mechanisms induced by tilt. The application of PID revealed that this response is determined by an increase of both the redundant and synergistic contributions of MAP to HP and MCBv (Fig. 4d), with unchanged unique contributions (Fig. 4c). The balance measures revealed that the unique effects of MAP are directed exclusively towards MCBv, with almost absent unique effects on HP (Fig. 4e, top), and that the redundant effects prevail over the synergistic ones (Fig. 4e, bottom); the balance measures were not modulated significantly across conditions, whereas comparisons between unique terms and between redundancy and synergy were statistically significant within each condition (see # in Fig. 4e). Notably, none of the analyzed measures exhibited statistically significant differences when comparing the LT phase of the protocol with the SR or ET conditions.

**Fig. 4.**
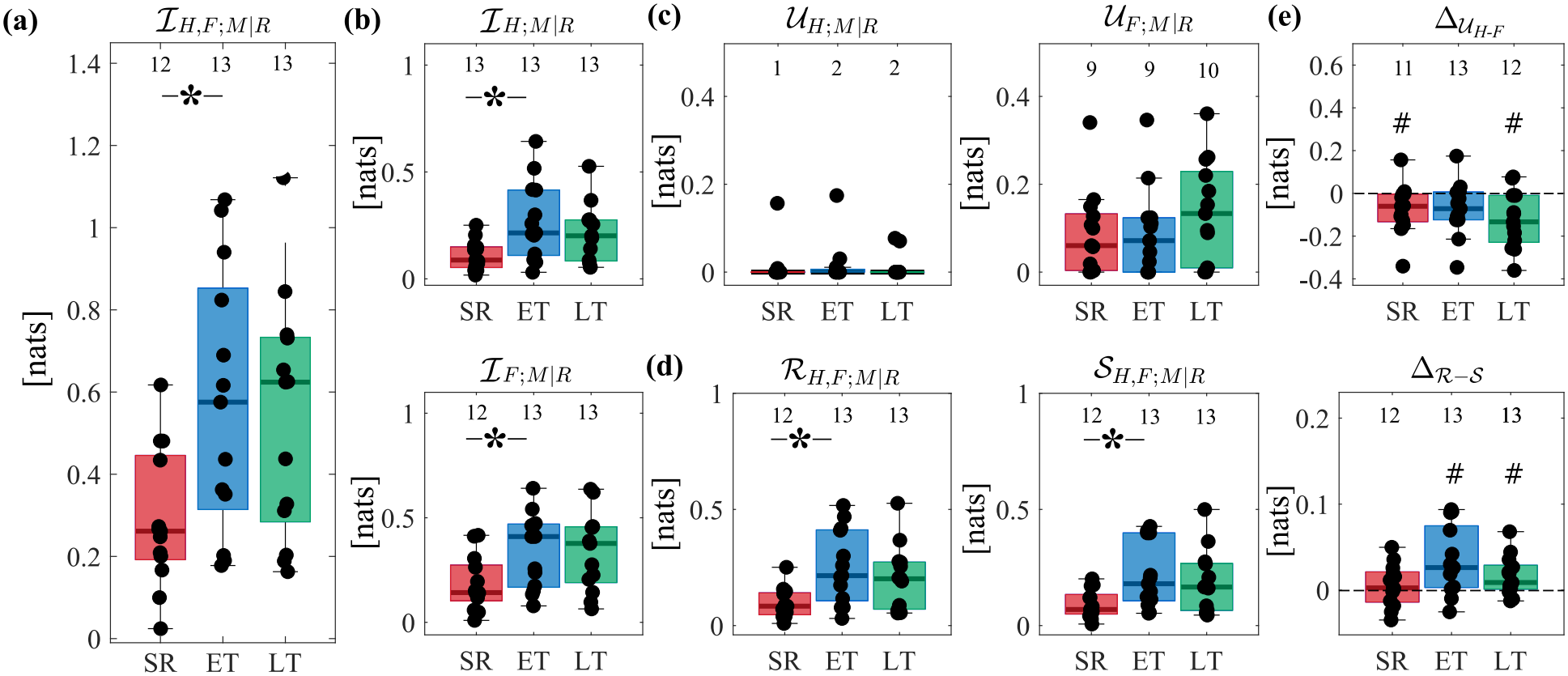
Analysis of cMI and PID in healthy controls (nonSYNC group). Plots depict the distributions (median and quartiles) and the individual values (black circles) of the cMI between the past values of MAP and the present values of HP and MCBv, taken either together (a) or separately (b), conditioned on the past of RESP, the unique information brought by the past of MAP to the present of HP or MCBv (c), the redundant and synergistic information brought by the past of MAP to the present of both HP and MCBv (d), and the balance between the two unique contributions and the redundant-synergistic contributions (e), computed during supine rest (SR, red), early tilt (ET, blue) and late tilt (LT, green). Values above each distribution indicate the number of subjects (out of 13) for which the measure was deemed as statistically significant according to surrogate data analysis. Statistical significant differences between pairs of distributions: *, ET vs. SR, LT vs. SR, LT vs. ET (p *<* 0.0167). # denotes statistical significant differences (p *<* 0.05) redundancy vs. synergy, and unique vs. unique within each condition

Fig. 5 depicts the analysis of cMI and PID performed on the SYNC patients. In this group, the response to tilt is basically the same as that observed for the healthy controls, as all the statistically significant increments of the information measures from SR to ET are preserved, with the exception of ℐ_*H*;*M*|*R*_. Additionally, all cMI and PID measures resulted significantly higher during LT compared with SR, except the unique contribution of MAP to HP that remained non-significant across conditions. Although no significant differences were detected LT versus ET, the higher values observed only in the SYNC group during the late phase of tilt especially for the measures involving MCBv as the target suggest that presyncope is associated with stronger CB interactions. The balance measures showed similar patterns to those observed for the nonSYNC group, with predominance of the unique effects of MAP on MCBv (negative values of 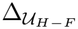) and of the redundant effects (positive values of Δ_*ℛ*−*S*_); a remarkable difference is the progressive decrease of 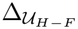 across conditions, which mirrors the progressive increase of *U*_*F* ;*M*|*R*_ and marks a statistically significant difference between LT and SR. As in the nonSYNC group, differences between unique terms and between redundancy and synergy were also statistically significant within conditions.

**Fig. 5.**
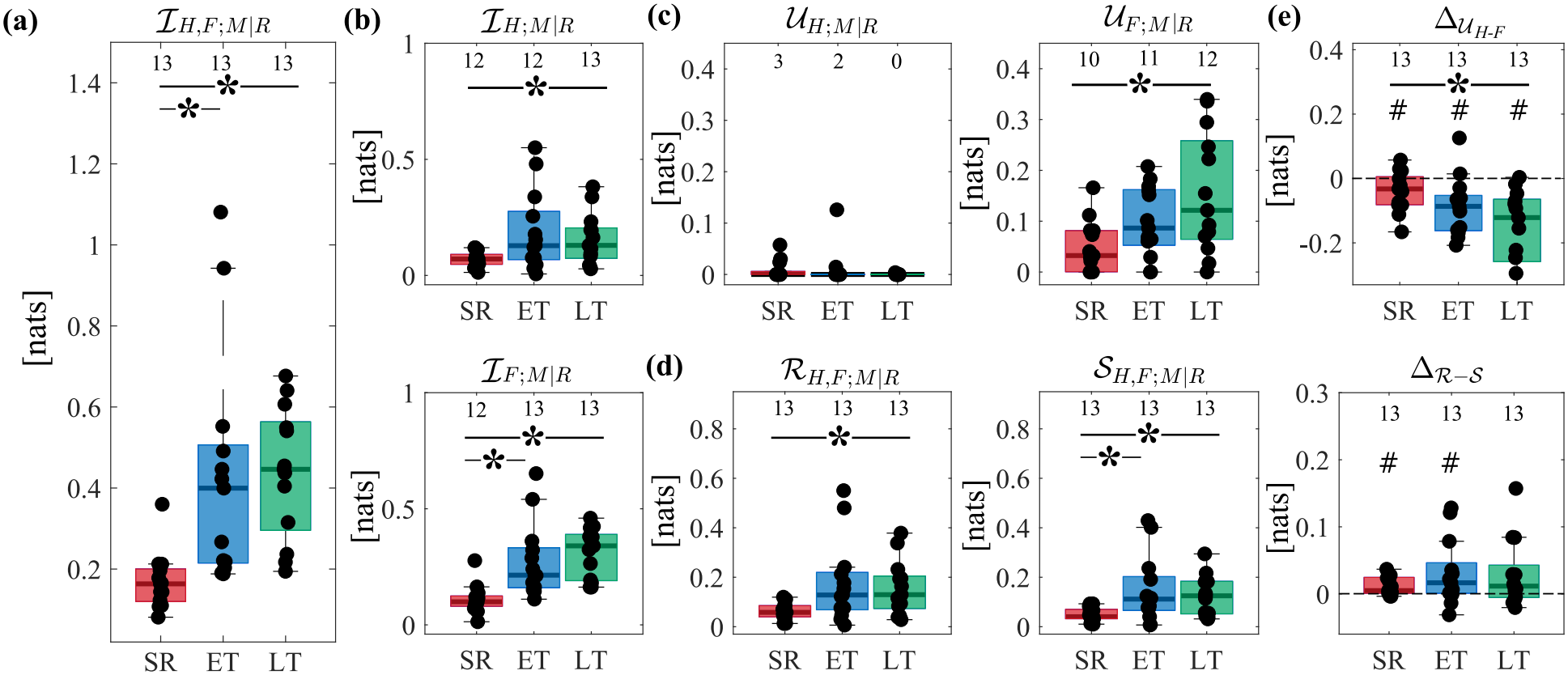
Analysis of cMI and PID in syncope patients (SYNC group). Plots and symbols are as in Fig. 4.

## IV. discussion

This study develops a PID-based information-theoretic framework to characterize how information about a common physiological input is represented across multiple outputs. In contrast to conventional analyses of SIMO systems which primarily characterize the individual input-to-output relationships, we adopt a backward information dynamics approach assessing how information about the past of the common input is jointly encoded in the present states of multiple outputs and disentangling its unique, redundant, and synergistic components. The application to CV and CB variability during orthostatic stress provides a proof of concept of the additional information that can be obtained from this framework beyond conventional input-output analyses. In the following, we interpret the results at three complementary levels: time-domain indices characterize the physiological response to orthostatic stress; the predictive information measured by cMI quantifies the amount of MAP-related information represented in the outputs; and PID further disentangles how this information is uniquely, redundantly or synergistically distributed across the HP and MCBv outputs.

### A. Physiological response and conditional information dynamics

The time-domain indices confirmed the expected physiological adaptation to orthostatic stress in both groups [33], [37], [38]. In nonSYNC subjects, tilt induced a significant reduction in mean HP, reflecting the shift toward sympathetic predominance and vagal withdrawal associated with orthostatic stress, and the baroreflex activation which follows gravitational pooling and reduced central blood volume [33]. These changes were accompanied by significant increases in the joint and individual cMI measures from SR to ET, indicating a greater amount of information about past MAP represented in both HP and MCBv dynamics during orthostatic stress. This finding is compatible with the enhanced involvement of CV and CB regulatory mechanisms associated with the autonomic and cerebral autoregulation adjustments to tilt [39], [40], [18], [41]. A broadly similar early response was observed in SYNC patients. However, these participants showed further changes during LT, including an increase in HP variability, and a marked reduction in MCBv. These late hemodynamic changes characterize the deterioration preceding presyncope and have been related to alterations in cerebral hemodynamics during tilt [38]. Consistently, the cMI measures were higher in LT than in SR, particularly those involving MCBv, indicating that the late physiological deterioration was accompanied by an increased representation of MAP-related information in the cardiovascular and, especially, cerebrovascular dynamics. Importantly, the cMI results quantify the amount of information associated with the outputs but do not establish how this information is distributed between them. Moreover, as in SYNC patients the relevant increase was observed between LT and SR without significant ET–LT differences, these findings should be interpreted as a late increase in MAP-related information with respect to the supine condition rather than a progressive increase of cMI throughout the tilt testing.

An important methodological contribution is the use of cMI measures where analyses are performed conditioning on past RESP dynamics. This allows us to account for respiratory influences on HP, through respiratory sinus arrhythmia, and on arterial pressure and cerebral hemodynamics [5], [6]. It also helps focus the analysis on low-frequency oscillations, associated with Mayer waves and predominantly reflecting sympathetic modulation [39]. Thus, conditional measures quantify MAP-related information in the outputs beyond respiratory contributions, which is further disentangled by PID.

### B. PID-based disentanglement of common-input information

The main methodological contribution of the proposed framework is the possibility of disentangling how information about a common input is uniquely, redundantly, or synergistically represented across multiple outputs. In the analyzed physiological setting, this decomposition provides an additional level of interpretation of the cMI results: rather than simply showing that MAP-related information increases during orthostatic stress, it allows us to determine whether such information is specifically represented in one output, shared between the two outputs, or emerges only from their joint consideration [19], [21], [26].

In nonSYNC subjects, the increase in joint and individual cMI measures during ET was accompanied by significant increases in both redundant and synergistic information, whereas the unique contributions remained substantially unchanged. Thus, the normal orthostatic response was characterized not only by increased MAP-related information detected in HP and MCBv, but also by an increased amount of information shared between, or jointly represented by the two outputs. Therefore, the enhanced coupling associated with orthostatic adaptation is largely reflected in coordinated information represented across the CV and CB systems, rather than in a selective increase in information uniquely represented in either output. This result provides a new perspective on the concomitant evaluation of CV and CB interaction mechanisms performed in normal and impaired conditions [42].

A different pattern emerged in SYNC patients during the tilt phase preceding the onset of syncope. The higher cMI and PID values in LT than in SR, particularly for measures involving MCBv, occurred together with the late physiological deterioration described above. Most importantly, the unique MAP-related information represented in MCBv increased progressively across the experimental conditions, with a significant difference between LT and SR. Thus, while cMI indicates that more information about past MAP is represented in the outputs during LT, PID additionally reveals where this information is preferentially represented, i.e. within the output of CB regulation. This finding is compatible with an increasing involvement of CB regulatory mechanisms as SYNC patients approach presyncope [6], [38], and suggests a possible link with previous studies associating enhanced MAP–MCBv coupling with alterations in cerebral autoregulation [33], [18], [43]. However, since our analysis does not directly quantify the effectiveness of cerebral autoregulation, the increased unique contribution to MCBv should not be interpreted as direct evidence of impaired autoregulation, but more cautiously as an information-dynamic signature associated with the late CB response.

An important additional finding is the substantial contribution of redundant and synergistic information. Redundancy indicates that part of the MAP-related information is equally represented in the two outputs, whereas synergy identifies information that emerges only when HP and MCBv are considered jointly [21], [26]. These components would remain hidden if the analysis were restricted to separate input-output measures. The physiological application therefore illustrates the added value of backward PID in SIMO systems: it provides information not only on how much information about a common input is represented, but also on how that information is distributed across the outputs. In this case, redundant and synergistic information may be interpreted as reflecting the overlap and interplay between CV and CB mechanisms, quantified respectively in terms of the MAP-related information shared by the two outputs and of the information that emerges from jointly considering the outputs beyond that captured by either output alone. Accordingly, our results are consistent with the known activation of baroreflex and pressure-to-flow mechanisms induced by the postural challenge [39], [42], and may suggest an association between the over-activation of these mechanisms during prolonged tilt and the onset of postural syncope.

### C. Remarks and limitations

From a physiological perspective, it is worth noting that the CV and CB mechanisms considered here are embedded in closed-loop physiological interactions, in which outputs can in turn affect the common input. A full analysis in which the effects of multiple inputs on a common output are studied together with the effect of a common input on multiple outputs would therefore provide a more comprehensive characterization of the underlying network. The present study focuses on the SIMO configuration, which is particularly relevant for jointly investigating the baroreflex and cerebral autoregulatory pathways driven by MAP [5], [6].

Future studies could thus extend this framework to the complementary MISO configuration, considering the pathways converging onto MAP, including less explored but physiologically relevant mechanisms such as the mechanical effects of HP on MAP and the Cushing-related reflexes directed from CBv to MAP [33]. Further methodological considerations concern the interpretation of directionality and the implementation of PID. The proposed measures quantify information about the past of MAP represented in the present states of the outputs, conditional on the past of RESP, but they do not constitute a test of causality in the strict Granger sense [15]. Similarly, the term “backward” in our PID formulation refers exclusively to the source-target organization of the information decomposition [23] and should therefore not be interpreted as implying time reversal or a causal interpretation based on inverting the temporal direction of the underlying information measures. Moreover, the minimum MI redundancy function, although convenient and widely used for Gaussian data, represents one specific choice among several possible PID definitions and may affect the quantitative decomposition [26].

Finally, the most evident practical limitation of the data analyzed is the relatively small sample size which limits the generalizability of the physiological findings. Larger studies are needed to establish firmly the physiological and clinical relevance of the observed information-dynamic patterns, which may be altered not only in the presence of syncope but also with age.

## V. Conclusions

This study introduced a backward PID-based framework for disentangling information about a common input across multiple outputs in SIMO systems, while accounting for potential confounders. Applied to cardiovascular and cerebrovascular variability during orthostatic stress, the framework showed that the decomposition of conventional cMI measures into unique, redundant, and synergistic components reveals an increase in the MAP information uniquely represented into MCBv during the period preceding the onset of presyncope.

The main significance of the approach is to characterize how information about a common input is distributed across multiple outputs, rather than only quantifying the overall input-output dependence. This provides a complementary information-theoretic tool for the analysis of complex physiological systems.

The framework can be extended to SIMO systems with additional outputs and confounders, alternative PID definitions, and nonlinear information measures, and may be applied to other complex systems in which the dynamic distribution of common input information across multiple responses is physiologically meaningful, i.e. in the fields of computational physiology, neuroscience and beyond.

## VI. acknowledgements

This work was supported by the project “DARE – Digital lifelong pRevEntion initiative” (MUR, PNC D.D. 931 06/06/2022, code PNC0000002). Roberta Saputo was supported by DARE project.

